# Reduced Intraislet Somatostatin Restraint Drives Islet Hormone Hypersecretion in Obesity

**DOI:** 10.64898/2026.12.05.771545

**Authors:** Xuejiao Wang, Dan Li, Chunmei Zhou, Yawen Deng, Weiran Qian, Huan Wang, Tianming Zhang, Lan Geng, Sen Yang, Zhirun Han, Tengli Liu, Rui Liang, Lanqiu Zhang, Yulong Li, Qi Fu, Shusen Wang, Huixia Ren

## Abstract

Endogenous somatostatin (SST) restrains insulin and glucagon secretion within pancreatic islets, yet because SST acts locally, degrades rapidly in blood, and is released by multiple organs, its concentration at the site of action has never been measured and δ-cell function remains impossible to assess clinically. Using the low-affinity fluorescent sensor SST1.0, we directly quantified intraislet SST in mouse and human islets. Glucose stimulation generated submicromolar-to-micromolar SST fields—orders of magnitude above the ∼1 nM *K*_d_ of somatostatin receptors—through discrete, vesicle-sized release events, establishing a strong paracrine brake that tonically suppresses insulin and glucagon secretion. In obese mice, SST secretion declined with body weight (from 476 nM to 84 nM in *ob/ob*; ∼40 nM per 10 g; r = −0.92) as δ-cell number declined and per-cell output fell; the weakened restraint elevated cAMP and Ca²⁺ and drove hormone hypersecretion, which exogenous SST reversed. Human islets showed conserved glucose-dependent SST dynamics, with fewer δ cells in overweight donors. Finally, a δ-cell reduction index derived from combined insulin and glucagon hypersecretion correlated strongly with BMI, providing a clinically accessible metric of δ-cell function.

---

Pancreatic islets are micro-organs that maintain glucose homeostasis through the coordinated secretion of insulin from β cells, glucagon from α cells, and somatostatin (SST) from δ cells. Although δ cells comprise only ∼5% of the islet, they regulate both neighbors: SST receptors are expressed on α and β cells^1–3^, and SST potently suppresses glucagon and insulin secretion^4^. Deleting *Sst* in mice augments insulin and glucagon release^5^, confirming that endogenous SST normally restrains islet output^3,6^.

SST acts locally. Circulating concentrations fall below the levels needed to activate SST receptors, and the peptide’s plasma half-life is short^7,8^; islet SST therefore signals by paracrine, not endocrine, routes. δ-Cell morphology suits this role: neuron-like filopodia contact many neighboring α and β cells, so a few δ cells can regulate the entire islet^9,10^. Interstitial SST may thus reach receptor-activating concentrations despite the cells’ scarcity.

These same properties, however, make δ-cell function invisible in the clinic. Because SST degrades within minutes of release and is secreted by multiple organs, circulating SST concentrations do not reflect islet δ-cell activity, and no clinical assay reports on the intraislet brake. How this restraint falters in metabolic disease has consequently remained unclear. Obesity is the dominant driver of type 2 diabetes, and disordered islet hormone secretion is among its earliest endocrine lesions^11,12^. Long before fasting glucose rises, obese individuals secrete more insulin: basal and glucose-stimulated release increase with adiposity^13^, exceeding what insulin resistance alone demands^14^. Sustained hypersecretion may hasten β-cell exhaustion and the progression from compensated insulin resistance to diabetes^15,16^.

Insulin is not the only islet hormone in excess. Fasting glucagon is elevated in obesity and type 2 diabetes, and glucose fails to suppress it after meals^17–19^. Hyperglucagonemia drives hepatic glucose production and raises fasting and postprandial glucose^17^. Its proposed causes include impaired α-cell glucose sensing, resistance to insulin’s restraint^20^, and amino-acid–driven stimulation^21^.

Weakened δ-cell signaling could explain both defects at once. SST restrains precisely the two hormones over-secreted in obesity, yet because endogenous SST has never been measured at its source, whether δ-cell output changes in obesity—and how such changes reshape insulin and glucagon secretion—has remained untestable. The concentration of the endogenous brake, its dynamics, and its behavior in disease are all unknown quantities, and δ-cell status in patients can only be inferred indirectly.

Recent advances in biosensor technology offer a solution. G protein–coupled receptor activation–based (GRAB) sensors report endogenous ligand concentrations with high spatiotemporal resolution^22^. Here we expressed the SST GRAB sensor SST1.0^23^ in intact mouse and human islets and quantified endogenous SST under lean and obese conditions. Glucose stimulation builds submicromolar-to-micromolar SST fields within islets—orders of magnitude above the affinity of islet receptors (∼1 nM *K*_d_^24–26^)—through discrete release events every few tens of seconds, and this strong restraint tonically suppresses insulin and glucagon. In obesity, islets contain fewer δ cells that each secrete less SST; the deficit scales inversely with body weight and, by relieving cAMP- and Ca²⁺-mediated restraint, drives hyperinsulinemia and hyperglucagonemia. Glucose-dependent SST dynamics are conserved in human islets, and islets from overweight donors contain fewer δ cells. Finally, because circulating SST cannot be measured, we derived a clinically accessible index of δ-cell function from the combined basal hypersecretion of insulin and glucagon; this index correlates strongly with BMI. In independent human pancreatic specimens the intra-islet SST ratio declines with BMI—two convergent correlates of weakened δ-cell restraint. These results causally link δ-cell brake failure to islet hormone hypersecretion in mice, and identify in humans a clinically accessible means to quantify this defect.

## Results

### An SST1.0 GRAB sensor reports supra-threshold endogenous somatostatin in intact islets

To monitor endogenous SST *in situ*, we used the GPCR-activation-based sensor SST1.0^23^, which fluoresces upon ligand binding at the membrane of sensor-expressing cells. We generated mice expressing SST1.0 in δ cells (*Sst-Cre*⁺/⁻; *SST1.0*^f/+^) or β cells (*Ins1-Cre*⁺/⁻; *SST1.0*^f/+^), imaged intact islets by spinning-disk confocal microscopy (Fig. 1A), and segmented single cells with Cellpose-SAM^27^. Native SSTR2 and SSTR3 bind SST with affinities of 0.2–1.3 nM and 0.3–1.6 nM^24–26^, respectively, whereas SST1.0 binds SST at ∼130 nM^23^; the sensor therefore responds only to release events that far exceed the activation threshold of endogenous receptors, providing a readout of strong, supra-threshold SST.

**Fig. 1.**
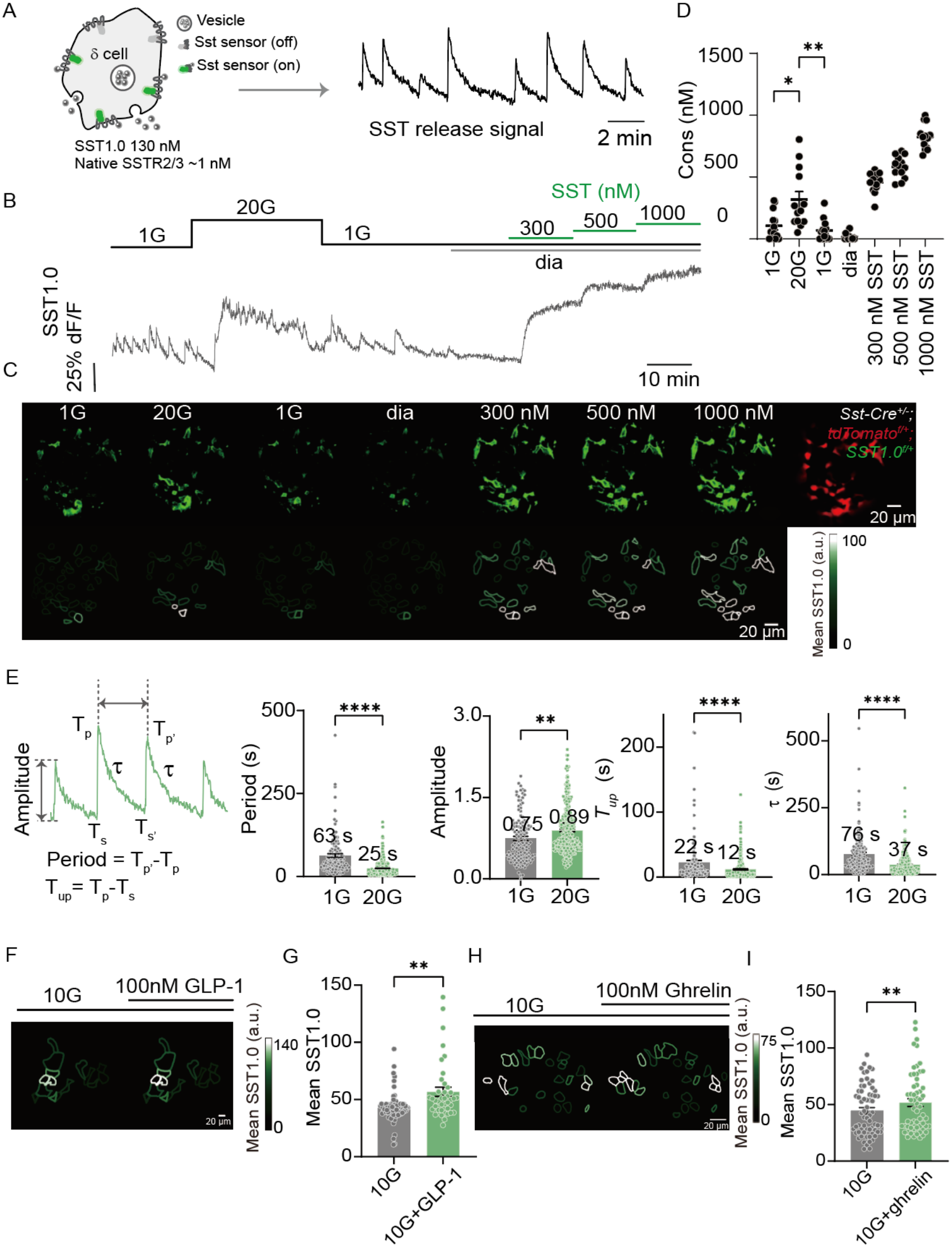
Glucose evokes supra-threshold SST release from δ cells and builds a strong intraislet paracrine field. **A.** A genetically encoded sensor for real-time monitoring of somatostatin release from pancreatic δ-cells in intact islets. Schematic diagram illustrating the working principle of the low-affinity fluorescent sensor SST1.0. A representative trace of pulsatile SST release recorded is shown. **B.** Representative time course of SST1.0 fluorescence (*ΔF/F*) from δ-cells in an intact islet. Islets were sequentially exposed to 1 mM glucose (1G), 20 mM glucose (20G), 1G, diazoxide (dia), and increasing concentrations of exogenous somatostatin (300–1000 nM). The horizontal bar indicates the duration of each treatment. Scale bar, 10 min. **C.** Representative Imaging of SST1.0 sensor fluorescence (green) in pancreatic islets from *Sst-Cre^+/-^;SST1.0^+/-^;tdTomato^+/-^* mice. Showing responses to the same stimulation protocol as in **B**. The rightmost panel shows tdTomato expression (red) in δ-cells. Lower panels show corresponding segmentation masks of δ-cells.Scale bar, 20 μm. The color bar indicates mean SST1.0 signal intensity (a.u.). **D.** Quantification of SST concentrations under each condition (1G, 20G, 1G post-washout, dia, 300/500/1000 nM SST), n = 13 cells from 3 islets of 3 mice. Bars represent mean ± SEM (standard error of mean). Statistical significance was determined by one-way ANOVA with Kruskal-Wallis tests (*p < 0.05, **p < 0.01, ****p < 0.0001). **E.** Analysis of oscillatory SST release dynamics in 1 mM vs. 20 mM glucose. Left: Schematic of parameters quantified (period, amplitude, *T*_up_ and τ). Right: Bar graphs showing period, amplitude, *T*_up_ and decay time constant (τ) in 1 mM and 20 mM glucose. n = 125 events from 14 islets of 3 mice for 1G and n = 319 events from 14 islets of 3 mice for 20G. Data are mean ± SEM (****p < 0.0001, ***p < 0.001 by unpaired t test). **F.** Representative segmented images and traces of SST1.0 fluorescence in islets exposed to 10 mM glucose (10G) and subsequent 100 nM GLP-1. Scale bar, 20 μm. The color bar indicates mean SST1.0 signal intensity (a.u.). **G.** Quantification of mean SST1.0 fluorescence intensity in 10G and 10G + GLP-1 conditions (***p < 0.001 by paired t test). n = 73 cells (10G) and 40 cells (10G + GLP-1) from 3 islets of 3 mice. **H.** Representative segmented images of SST1.0 fluorescence in islets exposed to 10G and subsequent 100 nM ghrelin. Scale bar, 20 μm. The color bar indicates mean SST1.0 signal intensity (a.u.). **I.** Quantification of mean SST1.0 fluorescence intensity in 10G and 10G + ghrelin conditions (*p < 0.05 by paired t test). n = 65 cells (10G) and 59 cells (10G + ghrelin) from 3 islets of 3 mice.

### High glucose stimulated intraislet supra-threshold SST release

We imaged islets from *Sst-Cre^+/−^; SST1.0^f/+^; tdTomato^f/+^* mice, in which δ cells co-express SST1.0 and tdTomato (Fig. 1B and 1C). Elevating glucose from 1 mM to 20 mM triggered SST secretion, detected as an increase in SST1.0 fluorescence, and returning to low glucose restored basal secretion (Fig. 1B). Diazoxide, which hyperpolarizes δ cells by opening KATP channels, suppressed SST release, whereas perfusion with exogenous SST (300, 500, and 1,000 nM) elicited robust fluorescence responses, confirming sensor responsiveness (Fig. 1C). Fluorescence signals were converted to absolute SST concentrations using an equilibrium binding model calibrated with known standards (**Methods**). All concentrations reported below were obtained with this calibration. Quantitatively, 20 mM glucose raised intraislet SST to 200-800 nM (Fig. 1D, mean ∼300 nM), shortened the interval between release events from 63 to 25 s, increased peak amplitude from 0.75 to 0.89 *ΔF/F₀*, accelerated the initial rise from 22 s to 12 s, and hastened signal decay from 76 s to 37 s (Fig. 1E). Beyond glucose, both GLP-1 (Fig. 1F and 1G) and ghrelin (Fig. 1H and 1I) stimulated SST secretion. Together, SST1.0 resolves stimulus-dependent secretion from δ cells, and high glucose builds a strong, reversible paracrine SST environment within the islet.

### Optogenetic and pharmacological inhibition of δ-cell signaling reveals tonic paracrine restraint of insulin and glucagon secretion

We next tested the physiological function of this glucose-stimulated SST signal by perifusing single islets while measuring insulin and glucagon secretion, before and after SSTR blockade (Fig. 2A and 2B). At 10 mM glucose, insulin secretion increased and glucagon secretion decreased during the first 10 min (the first phase), after which both hormones declined toward basal levels (second-phase reduced secretion). The SSTR2 antagonist CYN154806 (100 nM) sharply increased secretion of both hormones, and washout reversed the effect (Fig. 2C and 2D). These results demonstrate that intraislet SST signaling is tonically active at stimulatory glucose, exerting paracrine restraint on both insulin and glucagon secretion and thereby shaping the second-phase decline. To confirm that this restraint reflects ongoing δ-cell activity, we used islets from *Sst-Cre^+/-^;Ai35^f/+^;tdTomato^f^*^/+^ mice, in which δ cells express the light-gated proton pump Arch^28^, with SST1.0 delivered by adenovirus (Fig. 2E). A 10-min illumination (561 nm) progressively reduced the SST1.0 signal; the decline halted and reversed after light offset (Fig. 2F–2H). Suppression scaled with illumination duration: a 5-min pulse produced a smaller decrease that recovered within 5–10 min (Fig. 2I-2J). Thus, at high glucose, δ cells continuously maintain the intraislet SST tone that restrains insulin and glucagon secretion.

**Fig. 2.**
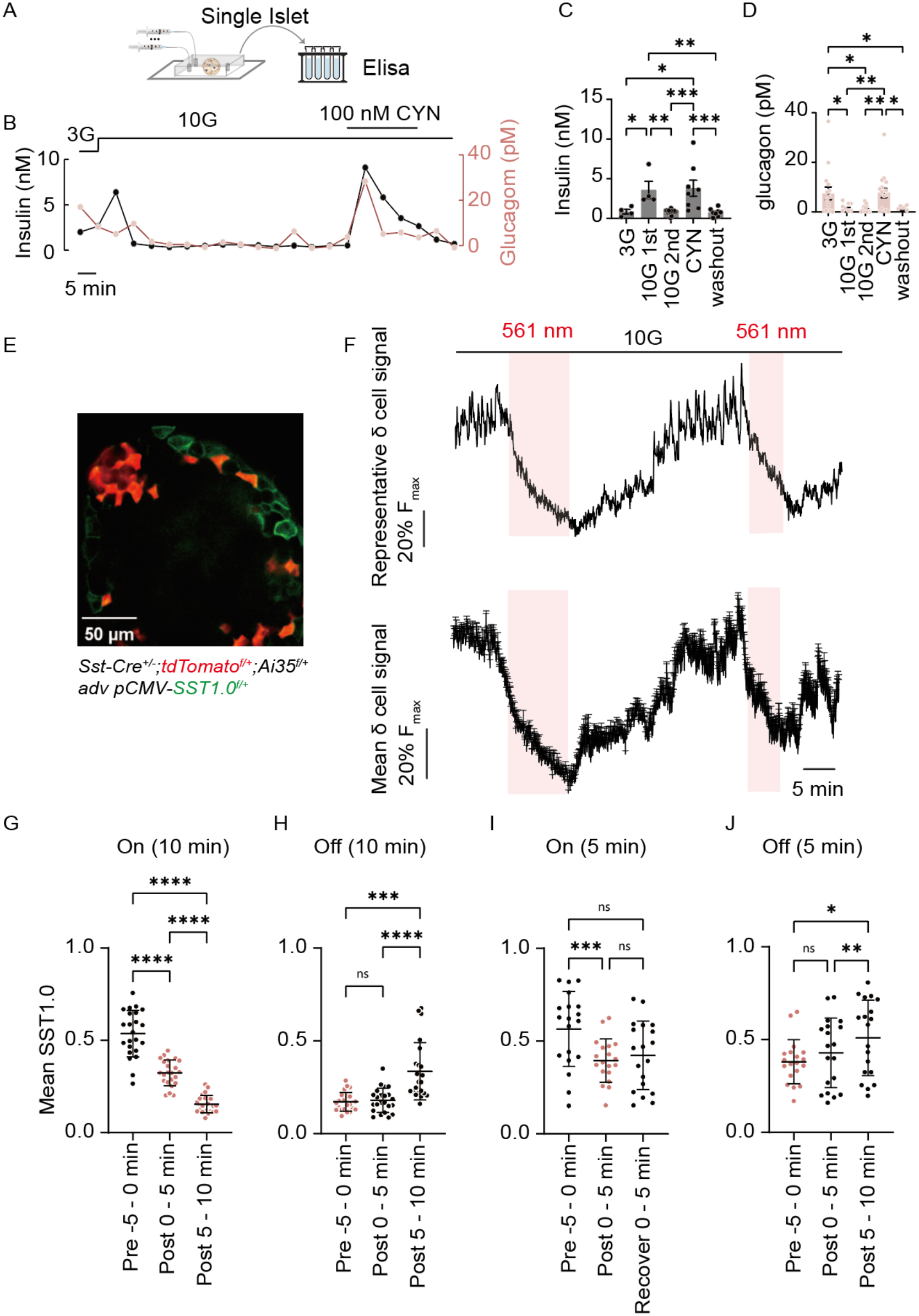
Intraislet SST tonically restrains insulin and glucagon secretion. **A.** Schematic of the single-islet perifusion assay. A single isolated islet was continuously perifused with speed of 200 ul/hour, and effluent fractions were collected for measurement of insulin and glucagon by ELISA. **B.** Representative secretion trace from one perifused islet. Insulin (black circles; left axis, nM) and glucagon (pink circles; right axis, pM) were monitored over time during sequential superfusion with 3 mM glucose (3G), 10 mM glucose (10G), and 100 nM CYN, followed by washout. Scale bar, 5 min. **C.** Quantification of insulin secretion (nM) under the indicated conditions: 3G, first 10 mM glucose stimulation (10G 1st), second 10 mM glucose stimulation (10G 2nd), 100 nM CYN, and washout. n = 8 events (3G), 5 events (10G 1st), 16 events (10G 2nd), 8 events (CYN), and 10 events (washout), all from 3 islets of 3 mice. Bars denote mean ± SEM. **D.** Quantification of glucagon secretion (pM) under the same conditions as in C. n = 11 events (3G), 11 events (10G 1st), 18 events (10G 2nd), 10 events (CYN), and 11 events (washout), all from 3 islets of 3 mice. Data are presented as mean ± SEM. Asterisks denote statistically significant differences between the indicated groups (*p < 0.05, **p < 0.01, ***p < 0.001; one-way ANOVA followed by the appropriate post hoc test). **E.** Maximum intensity projection of a *Sst-Cre^+/-^; tdTomato^+/-^; Ai35^+/-^* mouse islet, transduced with the adenoviral somatostatin sensor *adv pCMV-SST1.0*. tdTomato (red) labels δ-cells, and SST1.0 (green) reports somatostatin release. Scale bar, 50 μm. **F.** Representative time courses of SST1.0 fluorescence intensity in δ cells at single-cell (top) and mean (bottom) levels during stimulation with 10 mM glucose (10G). Red shaded regions indicate inhibitory phases induced by 561 nm illumination (10 min and 5 min). scale bar, 5 min. **G-H.** Quantification of SST1.0 signal intensity during the “On” and “Off” phases of the response under 10 min 561 nm illumination. Signals are compared across three times windows: Pre (baseline, -5 to 0 min), Post 0 – 5 min (0 – 5 min post-stimulation), and Post 5 – 10 min (5 – 10 min post-stimulation), n = 18 rois from 3 islets, 3 mice. **I-J.** Quantification of SST1.0 signal intensity during the “On” and “Off” phases under 5-min 561 nm illumination. Signals are compared across three times windows: Pre (baseline, -5 to 0 min), Post 0 – 5 min (0 – 5 min post-stimulation), and Recover (5 – 10 min post-stimulation), n = 14 rois from 3 islets, 3 mice.

### Endogenous somatostatin dynamics are blunted in islets from high-fat-diet-fed mice

Having established intraislet SST as a physiological brake, we next asked whether δ-cell restraint is compromised in obesity, in which hyperinsulinemia and hyperglucagonemia are well documented. We first examined diet-induced obesity (Fig. 3A).

**Fig. 3.**
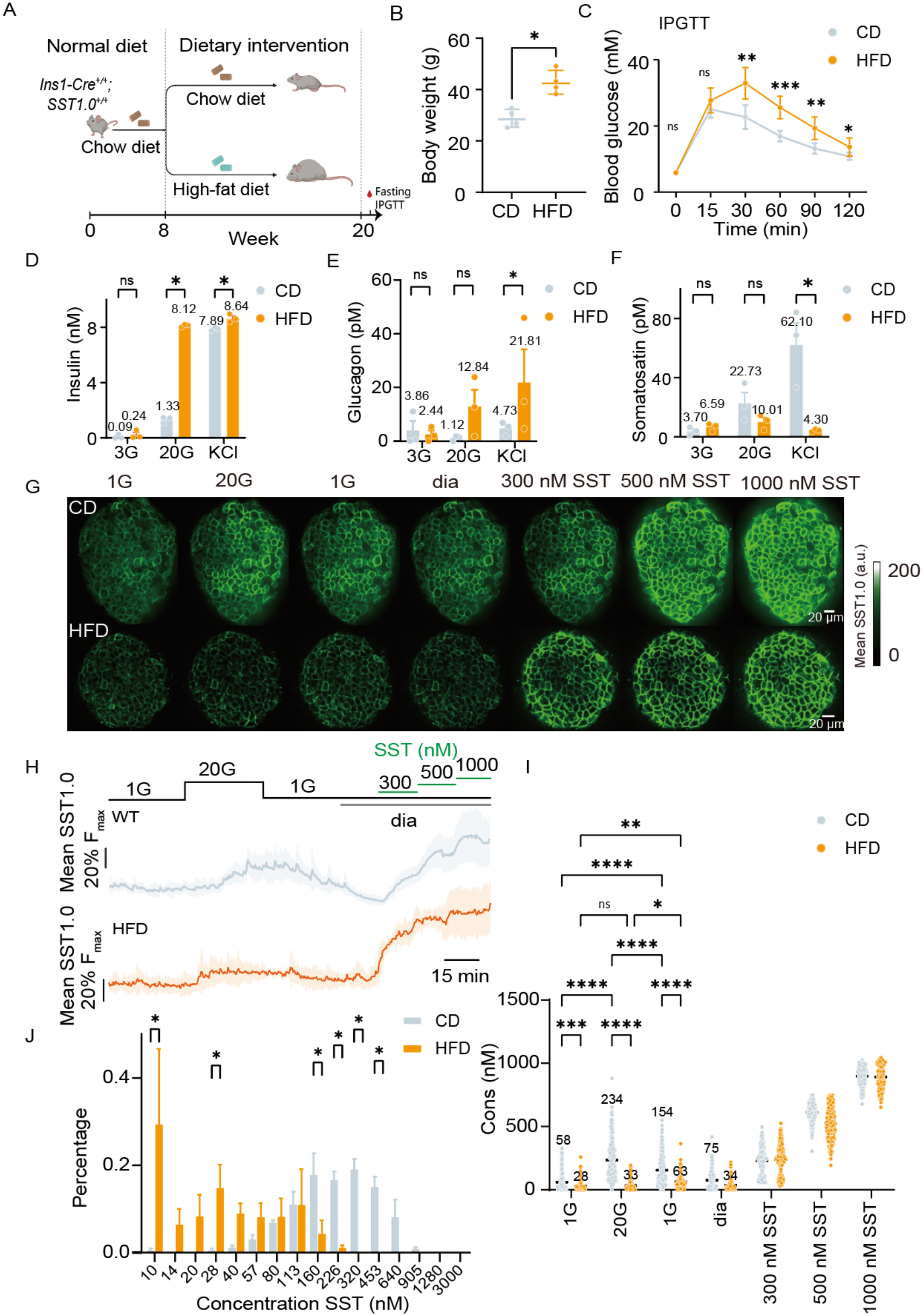
Diet-induced obesity blunts glucose-stimulated SST release and compresses intraislet SST exposure. **A.** Schematic timeline of dietary intervention. *Ins1-Cre^+/-^; SST1.0^+/-^* mice were separated at week 8 and maintained on control chow diet (CD) or high-fat diet (HFD) for 12 weeks, followed by fasting intraperitoneal glucose tolerance test (IPGTT) and *ex vivo* islet imaging. **B.** Body weight of CD and HFD mice at experimental endpoint, n = 4 CD mice and 4 HFD mice. **C.** Blood glucose curves during IPGTT in CD and HFD groups, n = 4 CD mice and 4 HFD mice. **D.** Glucose-stimulated insulin secretion in the supernatant, measured by ELISA (n = 3 islets of 3 CD mice and 3 islets of 3 HFD mice). **E.** Glucose-stimulated glucagon secretion in the supernatant, measured by ELISA (n = 3 islets of 3 CD mice and 3 islets of 3 HFD mice). **F.** Glucose-stimulated somatostatin secretion in the supernatant, measured by ELISA (n = 3 islets of 3 CD mice and 3 islets of 3 HFD mice). **G.** Representative SST1.0 sensor confocal images of intact islets from CD (upper) and HFD (lower) mice under sequential stimulation: 1 mM glucose (1G), 20 mM glucose (20G), 1 mM glucose washout (1G after 15 min), diazoxide (dia), and exogenous somatostatin (300, 500, 1000 nM SST). The color bar indicates mean SST1.0 signal intensity (a.u.). Scale bar, 20 μm. **H.** Averaged SST1.0 fluorescence traces (20% *F_max_*) from CD (blue) and HFD (orange) islets under the stimulation protocol indicated above. Shadow indicates the standard deviation. Scale bar, 15 min. **I.** Quantified somatostatin concentration (cons, nM) detected by SST1.0 sensor across sequential stimulations in CD versus HFD islets, n = 255 cells from 3 islets of 3 CD mice and 214 cells from 3 islets of 3 HFD mice. **J.** Distribution histogram of somatostatin concentration during 20 mM glucose stimulation in CD and HFD groups, n = 3 islets of 3 CD mice and 3 islets of 3 HFD mice.

We characterized islet hormone secretion dynamics in islets from mice fed a control diet (CD) or a high-fat diet (HFD) for 3 months. HFD-fed mice gained significantly more body weight and were glucose intolerant relative to CD controls (Figures 3B and 3C). Glucose-stimulated insulin and glucagon secretion were both elevated in HFD islets (insulin: 1.33 vs. 8.12 nM in 20G; glucagon: 1.1 vs. 12.8 pM in 20G; Fig. 3D and 3E). ELISA measurements showed that glucose-stimulated SST was reduced by 56% in HFD islets (22.73 vs. 10.01 pM in 20G, Fig. 3F). KCl stimulated SST is significantly reduced in HFD islets (62.10 vs. 4.30 pM in KCl). Because ELISA measures SST only after dilution into the perfusate—and thus underestimates the concentrations actually experienced by α and β cells—we imaged endogenous SST directly within intact islets using SST1.0 (Fig. 3G).

We characterized endogenous SST dynamics in CD and HFD islets. In CD islets, raising glucose from 1 to 20 mM increased estimated intraislet SST from 58 to 234 nM (4.0-fold; Figures 3H and 3I, **Supplementary Video 1**). Upon return to 1 mM glucose, SST fell to 154 nM, and diazoxide lowered it further to 75 nM, revealing a residual, diazoxide-sensitive component of release persisting after glucose washout. HFD islets showed a strikingly different profile: SST was 28 nM at 1 mM glucose and rose only to 33 nM at 20 mM (1.2-fold), demonstrating sharply reduced glucose-stimulated SST release (**Supplementary Video 2**). Because SST exposure varied substantially among β cells, we quantified its full distribution at high glucose (Fig. 3J): in control islets, β-cell SST exposure spanned 40–900 nM, whereas in HFD islets the distribution compressed to 10–200 nM. Together, diet-induced obesity markedly lowers endogenous SST concentrations and blunts glucose-dependent SST dynamics, weakening paracrine restraint within the islet.

### Endogenous SST inversely scales with body weight

To determine whether the SST deficit extends to genetic obesity, we generated sensor mice on a leptin-deficient background, obtaining *Ins1-Cre^+/-^;SST1.0^f/+^;ob21^+^*^/+^ (OB) mice and *Ins1-Cre^+/-^;SST1.0^f/+^;ob21^+^*^/-^ (WT) littermate controls (Fig. 4A). OB mice were severely obese (40–70 g; Fig. 4B) and glucose intolerant (Fig. 4C). ELISA measurements showed that glucose-stimulated SST was reduced by 35% in OB islets (59.1 vs. 38.6 pM in 20G, Fig. 4D). KCl stimulated SST is significantly reduced in OB islets (107.8 vs. 46.3 pM in KCl). We imaged endogenous SST in isolated islets from both genotypes (Fig. 4E). In WT islets, SST rose from 154 nM at 1 mM glucose to 476 nM at 20 mM (3.1-fold, Figures 4F and 4G), whereas OB islets reached only 50 nM at 1 mM and 84 nM at 20 mM (1.7-fold), confirming a severe loss of glucose-dependent SST release. β-cell SST exposure was heterogeneous: under high glucose it spanned 100–1,000 nM in WT islets but was compressed to 20–200 nM in OB islets (Fig. 4H).

**Fig. 4.**
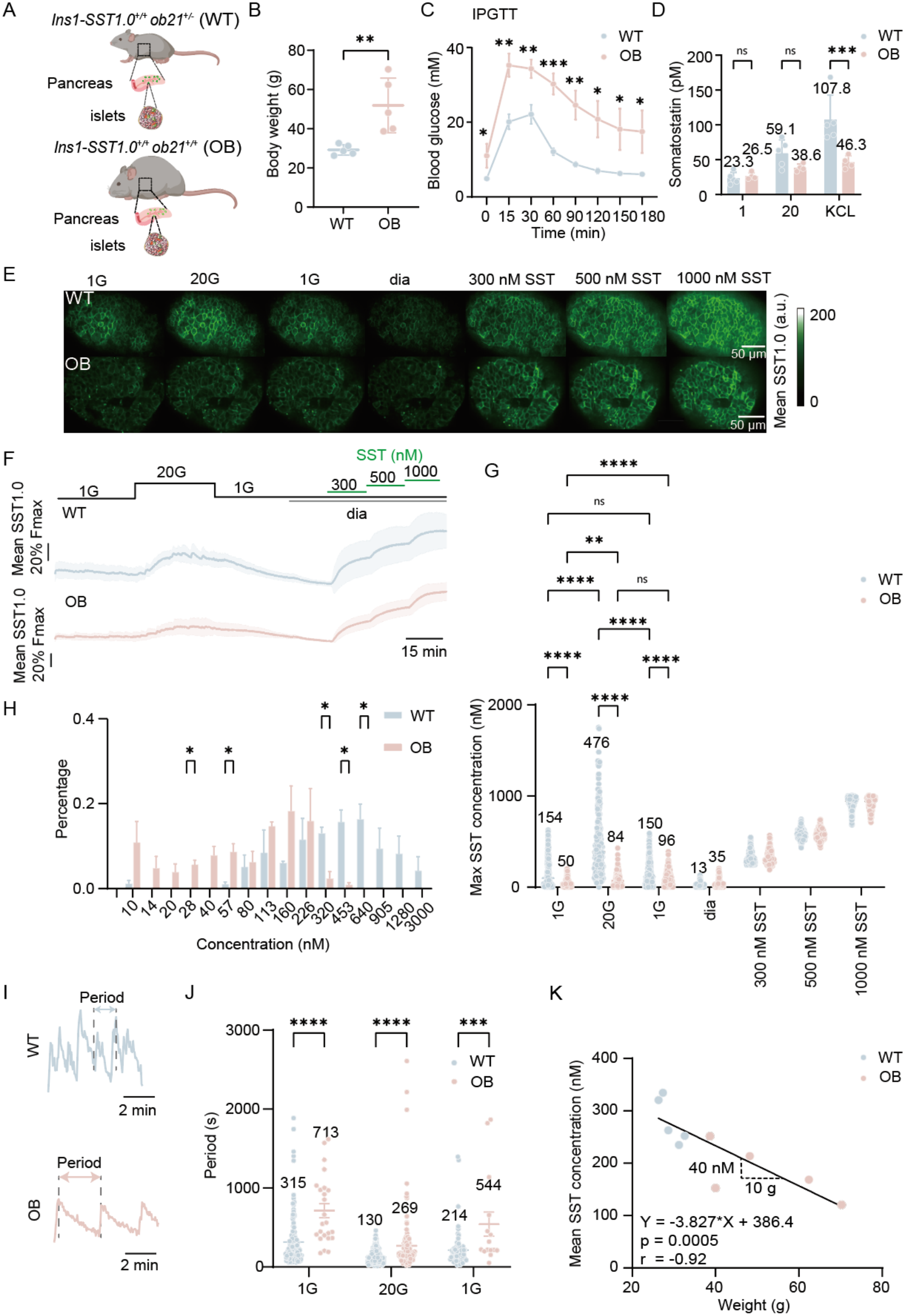
Intraislet SST declines continuously with body weight in *OB* mice. **A.** Schematic diagram of experimental groups. *Ins1-Cre^+/-^; SST1.0^+/-^; ob21^+^*^/-^ (WT, lean control) and *Ins1-Cre^+/-^; SST1.0^+/-^; ob21^+^*^/+^ (OB, obese) mice were used for characterizations. **B.** Body weight of WT and OB mice, n = 5 WT and 5 OB mice. **C.** Blood glucose concentration during intraperitoneal glucose tolerance test (IPGTT) in WT and OB animals, n = 5 WT and 5 OB mice. **D.** Glucose-stimulated somatostatin secretion in the supernatant, measured by ELISA (n = 5 islets of 3 WT mice and 4 islets of 3 OB mice). **E.** Representative images of islet SST1.0 signal in WT and OB islets under 1G, 20G, 1G, dia, and 300, 500, and 1000 nM SST. Scale bar, 50 μm. The color bar indicates mean SST1.0 signal intensity (a.u.). **F.** Averaged SST1.0 fluorescence traces (20% *F*_max_) from WT (upper) and OB (lower) islets under the stimulation protocol indicated **E**. Shadow indicates the standard deviation. Scale bar, 15 min. **G.** Quantification of SST concentration (Cons, nM) under 1G, 20G, 1G, dia, and 300, 500, and 1000 nM sst in WT and OB islets. Each dot represents one δ-cell/islet. ****P < 0.0001, **P < 0.01; ns, not significant. n = 253 cells from 3 islets of 3 WT mice and 322 cells from 3 islets of 3 OB mice. **H.** Percentage distribution of δ-cell responses across the indicated SST concentrations (nM) in WT and OB groups. *p < 0.05. n = 3 islets of 3 WT mice and 3 islets of 3 OB mice. **I.** Representative traces of the SST secretion signal illustrating the secretion period in WT and OB islets. **J.** Quantification of the oscillation period under 1G, 20G, and 1G in WT and OB groups. n = 133 (1G), 318 (20G) and 77 (1G) cells from 3 islets of 3 WT mice. n = 24 (1G), 122 (20G) and 15 (1G) cells from 3 islets of 3 OB mice. ****p < 0.0001, ***p < 0.001. **K.** Correlation between SST concentration (nM) and body weight (g) in WT and OB mice. Pearson correlation: r = −0.9152, p = 0.0005. n = 5 islets of 5 WT mice and 5 islets of 5 OB mice. Data are presented as mean ± SEM. Group comparisons were performed using an unpaired/paired two-tailed Student’s t test or one/two-way ANOVA followed by the appropriate post hoc test, as applicable.

We next quantified the interval between secretion events and found that these were markedly prolonged in OB islets (Fig. 4I, **Supplementary Video 3**): at 1 mM glucose, the inter-event interval increased from 315 s in WT to 713 s in OB; at 20 mM glucose, from 130 s to 269 s; and upon return to 1 mM glucose, from 214 s to 544 s (Fig. 4J). These data indicate that per-cell SST output declines in OB δ cells, with fewer release events occurring at both basal and stimulatory glucose.

Across the full cohort, endogenous SST concentration was strongly and inversely correlated with body weight (r = −0.92, p = 0.0005, n = 5 WT and 5 OB mice; Fig. 4K): each 10 g increase in body weight corresponded to a ∼40 nM decrease in SST.

### Reduced SST drives hormone hypersecretion through cAMP and Ca²⁺

We next tested whether reduced SST tone impairs the islet hormone-secretion brake (Fig. 5A). WT islets showed a first phase of insulin secretion followed by declined second-phase secretion (Fig. 5B and 5C). SSTR blockade with CYN significantly increased insulin secretion (Fig. 5D), indicating tonic restraint by endogenous SST; exogenous SST produced no further suppression, suggesting that endogenous restraint was already saturating. In contrast, OB islets secreted more insulin at both the initial and sustained phases, losing the second-phase decline (Fig. 5E, 5F and 5G). Consistent with weakened paracrine restraint, CYN increased insulin secretion markedly in WT islets but had a much smaller effect in OB islets (Fig. 5H and 5I). Exogenous SST suppressed insulin secretion in OB islets (Fig. 5J), indicating that SSTR signaling remains intact and that the defect lies in SST supply rather than receptor responsiveness.

**Fig. 5.**
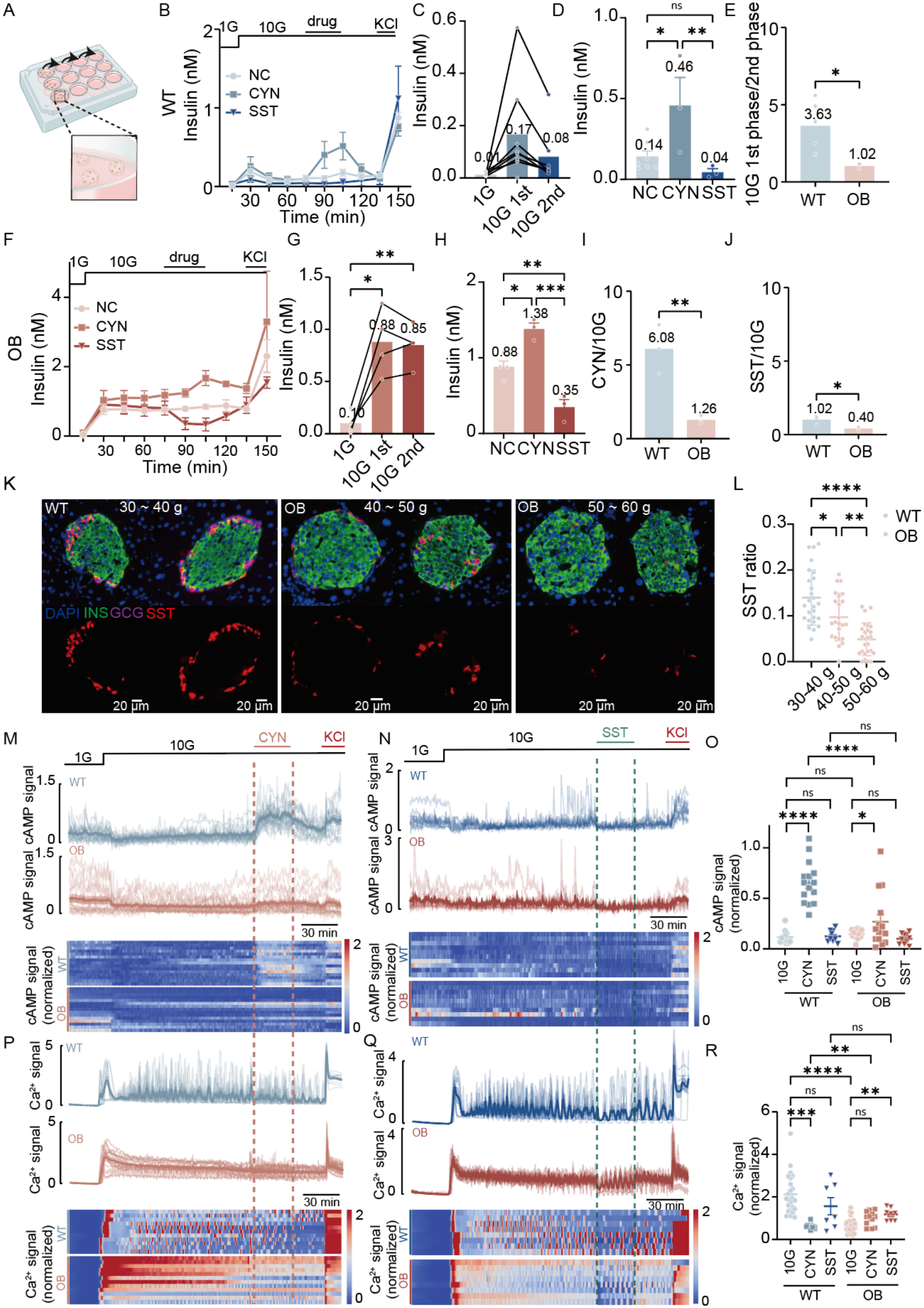
Loss of SST restraint elevates cAMP, disrupts Ca²⁺ oscillations, and drives insulin hypersecretion in *OB* islets. **A.** Schematic of the islet glucose stimulated insulin secretion assay layout in a 12 well plate. **B.** Time course of insulin secretion from WT islets under NC (n = 7 islets from 3 mice), CYN (n = 3 islets from 3 mice), or SST (n = 3 islets from 3 mice) treatment, sequentially challenged with 1G, 10G, drug (10+drug), and KCl. Insulin was measured in the supernatant by ELISA (ng/mL). **C.** Insulin secretion from WT islets at 1G, the first 10G stimulation (10G 1st), and the second 10G stimulation (10G 2nd), under NC. **D.** Quantification of insulin secretion from WT islets under NC, CYN, and SST in the presence of 10G. **E.** Ratio of the first to the second 10G secretion phase in WT and OB islets. **F.** Time course of insulin secretion from OB islets under NC (n = 4 islets from 3 mice), CYN (n = 3 islets from 3 mice), or SST (n = 3 islets from 3 mice) treatment, using the same sequential challenges as in (A). **G.** Insulin secretion from OB islets at 1G, 10G 1st, and 10G 2nd, under NC. **H.** Quantification of insulin secretion from OB islets under NC, CYN, and SST in the presence of 10G. **I.** CYN-induced insulin secretion relative to 10G in WT and OB islets. **J.** SST-inhibited insulin secretion relative to 10G in WT and OB islets. **K.** Representative immunofluorescence images of WT and OB islets co-stained for insulin (green), SST (red), and DAPI (blue); the SST channel is shown separately below. Scale bar, 20 µm. **L.** Quantification of the SST positive cell ratio in WT and OB islets with different body weights. SST ratio of pancreatic islets isolated from WT mice (30 - 40 g, n = 3 mice, 26 islets), OB mice (40 - 50 g, n = 4 mice, 23 islets), and OB mice (50 - 60 g, n = 3 mice, 26 islets). **M.** Dynamic cAMP traces from WT (top) and OB (bottom) islets sequentially stimulated with 1G, 10G, CYN, and KCl (dashed lines mark the CYN application window). The color bar represents normalized cAMP signal. Scale bar, 30 min. **N.** Same as **M**, sequentially stimulated with 1G, 10G, SST, and KCl. The color bar represents normalized cAMP signal. Scale bar, 30 min. **O.** Normalized cAMP signal quantified for WT 10G (13 islets), WT CYN (15 islets), WT SST (10 islets), OB 10G (13 islets), OB CYN (15 islets), and OB SST (10 islets) groups. n = 3 WT and 3 OB mice. **P.** Representative Ca²⁺ traces from WT and OB islets under 1G, 10G, CYN, and KCl. The color bar represents normalized Ca^2+^ signal. Scale bar, 30 min. **Q.** Representative Ca²⁺ traces from WT and OB islets under 1G, 10G, SST, and KCl. The color bar represents normalized Ca^2+^ signal. Scale bar, 30 min. **R.** Normalized Ca²⁺ signal quantified for WT 10G (24 islets), WT CYN (11 islets), WT SST (7 islets), OB 10G (24 islets), OB CYN (12 islets), and OB SST (8 islets) groups. n = 3 WT and 3 OB mice.

Immunostaining revealed a progressive reduction in δ-cell ratio that scaled with body weight (Fig. 5K and 5L). In parallel, SST secretion events became less frequent in OB islets at both basal and stimulatory glucose (Fig. 4J). Thus, reduced δ-cell mass and per-cell output jointly lower endogenous SST in OB islets.

Because cAMP and Ca²⁺ are the principal second messengers governing hormone secretion, we examined both in islets from WT (*Ins1-Cre^+/-^;GCaMP6f^f/+^;ob21^+^*^/-^) and OB (*Ins1-Cre^+/-^;GCaMP6f^f/+^;ob21^+^*^/+^) mice. Islets were transduced with adenovirus encoding RFlamp2, a red fluorescent cAMP reporter^29^, under a global promoter. At 10 mM glucose, the SSTR antagonist CYN raised cAMP in WT islets—evidence that endogenous SST tonically suppresses cAMP—but this effect was blunted in OB islets (Figures 5M and 5O); exogenous SST reduced cAMP in both genotypes (Fig. 5N and 5O). SST also tuned Ca²⁺ dynamics: WT islets displayed oscillatory Ca²⁺ activity, whereas OB islets showed a sustained plateau lacking oscillations (Figures 5P). Exogenous SST restored robust Ca²⁺ oscillations in OB islets, directly linking SST deficiency to altered Ca²⁺ dynamics (Figures 5Q and 5R). Together, these data support a model in which declining δ-cell output in obesity lowers intraislet SST, relieving cAMP- and Ca²⁺-mediated restraint and driving hormone hypersecretion.

### Glucose-dependent SST dynamics are conserved in human islets

We next tested whether the potent SST signal extends to human islets, imaging adenovirally delivered SST1.0 during stepped glucose transitions (Fig. 6A and 6B). Raising glucose from 3 to 20 mM increased the SST signal 1.8-fold and shortened secretory pulse intervals ∼2.6-fold (138 to 50 s); returning to 3 mM restored near-baseline signal (1.05-fold; 118 s interval), and a second stimulation reproduced the response (1.85-fold; 43 s interval) (Fig. 6C and 6D). SST rose and fell gradually over minutes, reflecting slow accumulation and clearance of the paracrine pool.

**Fig. 6.**
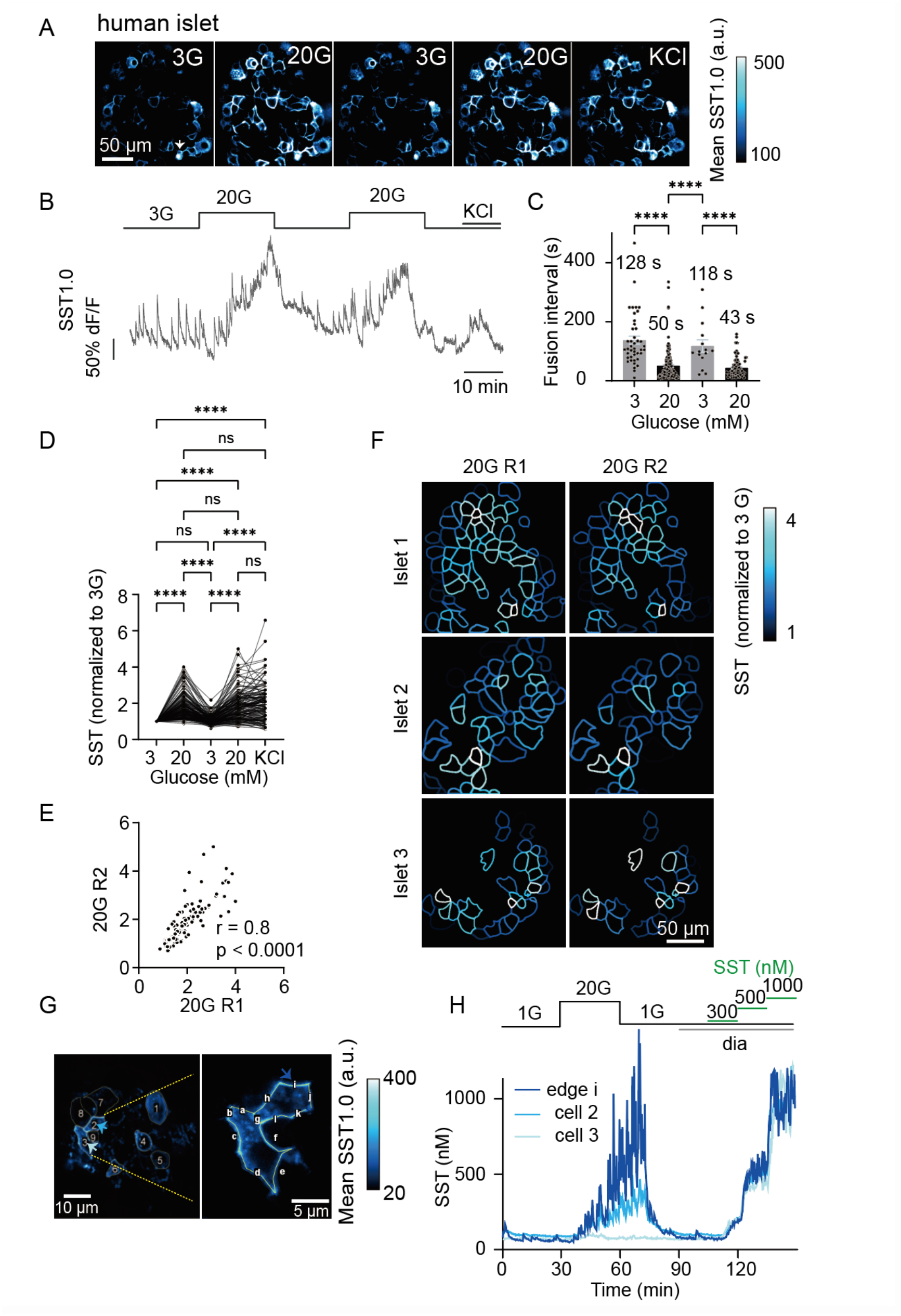
Human islet δ cells build glucose-dependent, micromolar SST gradients. **A.** Representative confocal images of SST1.0 sensor fluorescence in isolated human pancreatic islets under sequential stimulation with 3 mM glucose (3G), 20 mM glucose (20G), 3G, 20G, and 30 mM KCl. Scale bar, 50 μm. The color bar indicates SST1.0 signal intensity (a.u.). **B.** Representative time course of SST1.0 fluorescence (Δ*F/F*) from human δ-cells in an intact islet. The stimulation protocol includes two consecutive 20G challenges and a final depolarization with KCl. Scale bar, 10 min and 50% of the maximum Δ*F/F*. **C.** Quantification of somatostatin fusion intervals under 3G and 20G conditions. 20 mM glucose significantly shortens the fusion interval compared to 3G in both the first and second stimulation rounds. Data are presented as individual cell responses (dots) and group means (bars). Statistical significance was determined by one-way ANOVA with Tukey’s post hoc test (****p < 0.0001). n = 10 cells from 5 islets isolated from 3 human donors. **D.** Quantification of SST1.0 signal amplitude across all conditions, normalized to the 3G baseline. Each trace represents an individual cell’s response. Statistical comparisons between conditions are shown (****p < 0.0001; ns, not significant). n = 10 cells from 5 islets isolated from 3 human donors. **E.** Correlation analysis of SST1.0 signal amplitudes between the two 20G stimulation rounds (R1 vs. R2). The strong positive correlation (Pearson’s r = 0.8, p < 0.0001) indicates high response reproducibility. n = 155 cells from 3 islets isolated from 3 human donors. **F.** Representative segmented images of SST1.0 activity in 3 human islets during the first (20G R1) and second (20G R2) 20 mM glucose challenges. The color bar shows signal intensity normalized to the 3G baseline. Scale bar, 50 μm. **G.** Representative confocal images of SST1.0 sensor fluorescence in isolated human pancreatic islets under 20G. **H.** Quantification of mean SST1.0 fluorescence intensity at the cell edge and in intact cells following stimulation with 1G, 20G, dia, or SST (300, 500, or 1000 nM).

SST exposure was spatially structured. We defined a per-cell SST Secretion Index (SSI) as the signal increase at 20 mM relative to 3 mM glucose. Maximal response cells reached ∼500% of low-glucose levels (suggesting proximity to δ cells), whereas distant cells showed little change; high-SSI cells clustered, with SSI decaying with distance from cluster centers, and the spatial pattern was reproducible across successive stimulations (Fig. 6E and 6F). At membranes showing dynamic secretion events, local SST reached ∼1 µM at high glucose (Fig. 6G and 6H). Thus, despite their scarcity, δ cells build glucose-dependent, micromolar SST gradients that are conserved from mouse to human islets.

### A hormone-based δ-cell reduction index tracks BMI inversely to pancreatic δ-cell content across independent human cohorts

To test whether intraislet SST signaling is impaired in human obesity, we performed mixed-meal tolerance tests (MMTT) in lean and overweight individuals (BMI <25 and ≥25; Fig. 7A) and measured plasma glucose, insulin, C-peptide, and glucagon at fasting (0 min) and 30, 60, 120, 180 min after meal ingestion^30^. The overweight group showed impaired glucose tolerance together with prominent insulin, C-peptide, and glucagon hypersecretion (Fig. 7B–7E). Quantitatively, basal glucagon and C-peptide/insulin hypersecretion were positively correlated (Fig. 7F), consistent with a shared weakening of the intraislet inhibitory environment.

**Fig. 7.**
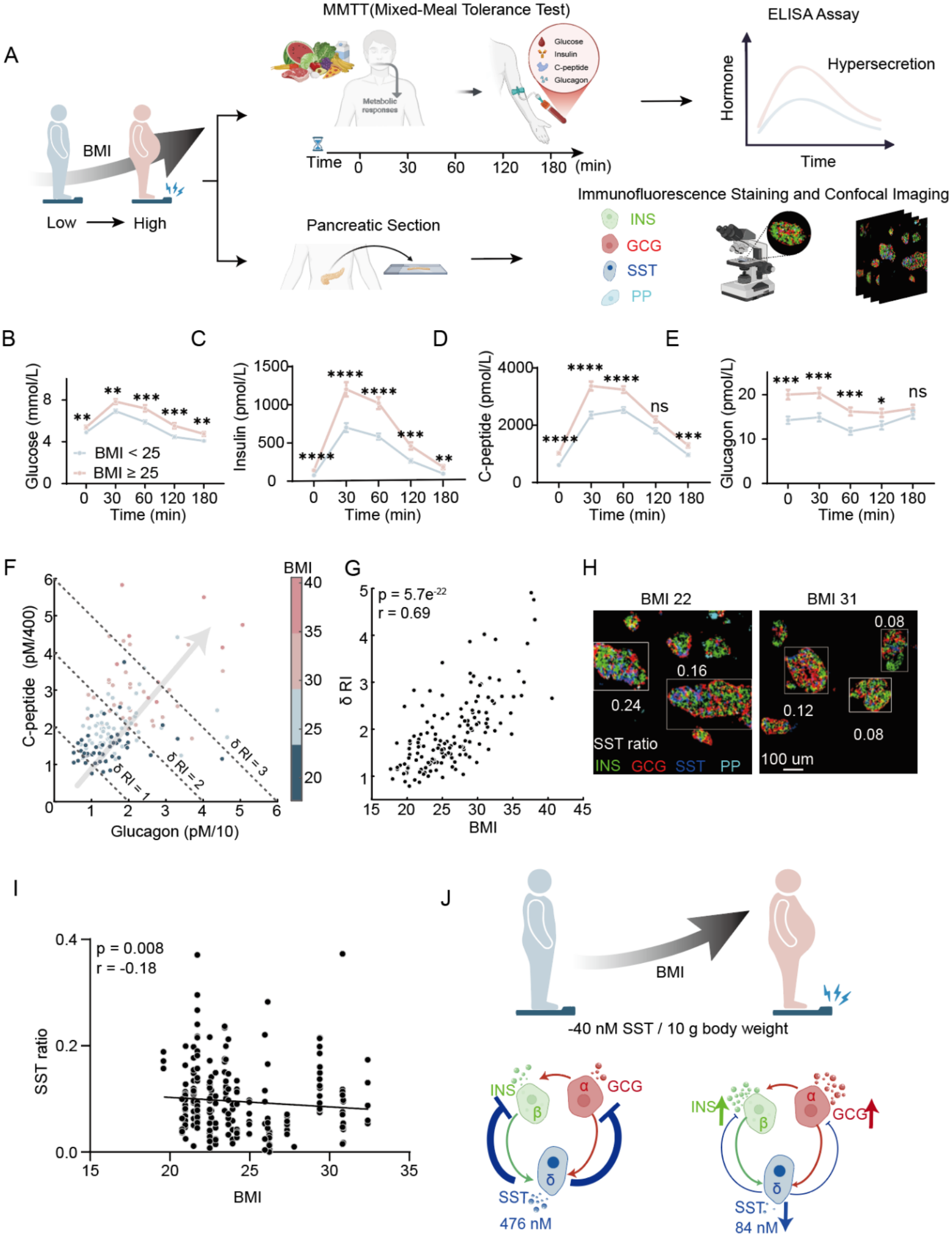
A hormone-based δ-cell reduction index tracks BMI and δ-cell mass in humans. **A.** Overview of the study design. Individuals spanning a low-to-high BMI range underwent a mixed-meal tolerance test (MMTT), with blood collected at 0, 30, 60, 120, and 180 min for ELISA-based measurement of circulating hormones (hypersecretion profile). In a separate cohort, pancreatic sections were fixed for immunofluorescence staining and confocal imaging of insulin (INS), glucagon (GCG), somatostatin (SST), and pancreatic polypeptide (PP) cells. **B.** Fasting and postprandial plasma glucose (mmol/L) in individuals with BMI < 25 (n = 64) and BMI ≥ 25 (n = 83) during the MMT. **C.** Plasma insulin (pmol/L) in the two BMI groups during the MMTT. **D.** Plasma C-peptide (pmol/L) in the two BMI groups during the MMTT. **E.** Plasma glucagon (pmol/L) in the two BMI groups during the MMTT. **F.** Correlation between fasting glucagon (normalized by a factor of 10) and fasting C-peptide (normalized by a factor of 400). The arrow indicates the direction of reduced δ-cell function captured by the δ-cell reduction index (δ-RI). Color indicates BMI. **G.** Correlation between the δ-cell reduction index (δ-RI) and BMI. **H.** Representative imaging mass cytometry of pancreatic islets from individuals at low and high BMI (BMI 22 and 31, respectively), co-stained for INS (green), GCG (red), SST (blue), and PP (light blue); the SST⁺ cell ratio of each islet is indicated. Scale bar, 100 µm. **I.** Correlation between the islet SST cell ratio and BMI; each dot represents one islet (n = 217 islets from 30 individuals). Pearson correlation: r = −0.18, p = 0.008. **J.** Schematic illustration showing that as BMI increases, intra-islet SST concentration decreases, leading to hypersecretion of insulin and glucagon. Data in (B–E) are presented as mean ± SEM. Asterisks denote significant differences between the BMI < 25 and BMI ≥ 25 groups at the indicated time points (*p < 0.05, **p < 0.01, ***p < 0.001, ****p < 0.0001; ns, not significant).

Because circulating SST does not reliably report δ-cell function, we sought to quantify the δ-cell brake indirectly from the very hormones it restrains. We defined a δ-cell reduction index (δ RI) as the mean of basal glucagon (normalized to 10 pM) and basal C-peptide (normalized to 400 pM) (Fig. 7F); the index thus integrates the degree of glucagon and insulin hypersecretion and, by extension, the loss of δ-cell restraint. The δ-cell reduction index correlated strongly with BMI (r = 0.69; Fig. 7G).

To ask whether δ-cell abundance varies with BMI in the human pancreas, we turned to an independent cohort of lean and overweight pancreatic donors^31^. Staining sections for SST, insulin, glucagon, and pancreatic polypeptide (PP), we quantified the δ-cell fraction as the SST⁺ area relative to the sum of all four hormone-positive areas (Fig. 7H). The δ-cell fraction correlated negatively with BMI (r = −0.18, p = 0.008; Fig. 7I).

Because hormone secretion and islet architecture were measured in separate cohorts, these data do not establish a within-individual link. Rather, they provide two convergent, cohort-level associations: BMI tracks a hormone-based readout of weakened δ-cell restraint in one cohort, and inversely tracks pancreatic δ-cell content in the other (Fig. 7J). These observations are consistent with the model that reduced δ-cell restraint accompanies insulin and glucagon hypersecretion in overweight humans, and nominate the δ RI— derivable from a single fasting blood draw—as a candidate clinical surrogate of δ-cell status, while direct validation against islet morphology in the same individuals remains to be established.

## Discussion

This study provides the direct measurements of endogenous somatostatin within intact islets and identifies its loss as a driver of the hormone hypersecretion of obesity. Three findings stand out. First, δ cells generate local SST concentrations reaching the micromolar range near their targets — orders of magnitude above the affinity of islet SSTRs — maintained by discrete fusion events every few tens of seconds. Second, obesity erodes this signal from two directions: islets contain fewer δ cells, and each remaining cell releases less. The decline is graded, scaling inversely with body weight. Third, the weakened signal is causal for hypersecretion: SSTR blockade loses its effect in *OB* islets, whereas exogenous SST restores Ca²⁺ oscillations and suppresses insulin and glucagon output. δ-cell failure is therefore not a bystander of obesity but a quantifiable contributor to its islet phenotype.

Our measurements resolve a longstanding puzzle: how a cell type comprising ∼5% of the islet restrains the other 95% and further tune glucose setting point of whole organism^32^. The answer is concentration. Because SSTRs have nanomolar affinity and the sensor reports only events above ∼130 nM, the transients recorded here represent the upper tier of a paracrine field that neighboring cells experience continuously. The heterogeneity of β-cell exposure (40–900 nM in control islets) then maps the geometry of this microdomain network rather than measurement noise. This view also explains the slow buildup and washout of signal in human islets: the paracrine pool reflects the balance of sparse release and diffusion.

The obesity phenotype converged across models. HFD-fed and *OB* mice both showed blunted glucose-dependent SST release and compressed exposure distributions. The continuous inverse correlation with body weight (r = −0.92) indicates a graded, progressive lesion rather than threshold failure. Reduced δ-cell mass echoes histological findings in humans with high BMI, suggesting that the mouse phenotype may generalize. What depletes or silences δ cells in obesity — lipotoxicity, inflammation, or dedifferentiation — remains to be determined.

Loss of SST restraint had coherent downstream consequences^33^. cAMP rose and glucose-evoked Ca²⁺ oscillations collapsed into a sustained plateau in *OB* islets; exogenous SST restored oscillatory dynamics. Because oscillatory Ca²⁺ paces pulsatile hormone release, its loss provides a plausible route to the elevated, dysregulated output. Physiologically, tonic SST restraint may match β- and α-cell workload to metabolic demand; its removal would increase secretory burden, potentially hastening β-cell exhaustion^15,16^ and — through hyperglucagonemia — driving hepatic glucose production^17^. SST deficiency thus offers a single upstream explanation for the twin hypersecretory defects of obesity.

The conservation of glucose-dependent SST dynamics in human islets, including micromolar concentrations at δ-cell-facing membranes, supports translational relevance. If δ-cell failure contributes to human islet dysfunction, protecting δ-cell mass or restoring δ-cell excitability could complement incretin-based therapies.

A practical corollary of these findings is that δ-cell function, though invisible to direct measurement, can now be estimated clinically. Because SST itself cannot be assayed meaningfully in blood, we reasoned that the hormones under its restraint report its status: the combined basal hypersecretion of insulin and glucagon quantifies the missing brake. The resulting δ-cell reduction index correlated strongly with BMI in our cohort and tracked the δ-cell fraction in donor pancreata. This provides, to our knowledge, the first quantitative and non-invasive correlate of intraislet δ-cell function in humans, and offers a readily testable metric for stratifying metabolic risk and monitoring δ-cell status in future clinical studies.

Therapeutically, however, SST is a difficult target: systemic SSTR agonism suppresses insulin as well as glucagon and worsens glycemia^34,35^, so simply replacing the missing peptide is not viable. Strategies that instead restore δ-cell mass or secretory function — rebuilding local restraint where it is needed — will require further exploration.

Several limitations qualify these conclusions. First, SST1.0’s ∼130 nM affinity restricts detection to high-amplitude events; subthreshold tonic release would go unreported, and our concentrations, calibrated by exogenous SST titration, are affected by local diffusion and degradation. Second, although exogenous SST rescued Ca²⁺ dynamics and secretion, whether restoring endogenous δ-cell function reverses hypersecretion *in vivo* remains untested. Third, the mechanistic basis of δ-cell loss in obesity is unresolved. Fourth, our human associations derive from two independent cohorts, so within-individual causality between δ-cell loss and hormone hypersecretion remains inferential rather than established.

In sum, direct imaging of endogenous somatostatin reveals a quantal, submicromolar-to-micromolar paracrine system that tonically restrains islet hormone output — and shows that obesity dismantles it. Restoring δ-cell restraint may offer a route to correcting the islet hypersecretion that precedes and promotes obesity-associated diabetes.

## Methods

### Animals

The animals were maintained in a specific pathogen-free animal facility at Capital Medical University, which was housed in a 12-hour light/12-hour dark cycle with a temperature of 22 °C and humidity levels of 40-60%. The animals had free access to water and chow diet. The experiments were approved by the Ethics Committee of Capital Medical University and performed at the animal facility of the same institution, which had accreditation from the Association for Assessment and Accreditation of Laboratory Animal Care International. Conditional double-transgenic *Ins1-Cre^+/-^; SST1.0^f/+^* mice were generated by crossing *Ins1-Cre* knock-in mice with CRISPR/Cas9-engineered ROSA26-LSL-EGE-HDX-0119-A conditional knock-in mice (C57BL/6N background, generated by Biocytogen, Beijing), in which Cre-dependent excision of the loxP-flanked STOP cassette enables β-cell specific expression of EGE-HDX-0119-A. At 8 weeks of age, *Ins1-Cre^+/-^; SST1.0^f/+^* mice were randomly divided into two groups (n = 10 per group) and maintained on either standard irradiated growth-reproduction chow diet or 60 kcal% fat purified high-fat diet (HFD, catalog #XTHF60) ad libitum for 12 weeks. Both diets were supplied by Jiangsu Xietong Pharmaceutical Bio-engineering Co., Ltd. *Sst-Cre^+^; tdTomato^f/+^; SST1.0^f/+^* mice were generated by first crossbreeding *Sst-Cre* mice (Jackson Laboratory, Strain #:013044) with *Rosa26-tdTomato^flox^* mice (Jackson Laboratory, Strain #:007909); resultant double-transgenic offspring were bred to homozygosity for the *Rosa26-tdTomato^flox^* allele, and subsequently crossed with SST1.0^f/+^ conditional knock-in mice to obtain the final triple-transgenic experimental animals. To produce triple-transgenic *Ins1-Cre^+/-^; SST1.0^f/+^; ob21^+/+^* mice, *Ins1-Cre^+/-^; SST1.0^f/+^* animals were sequentially intercrossed with heterozygous B6-ob (*B6/JGpt-Lep^em1Cd25^Gpt*, GemPharmatech, strain ID: T001461), a CRISPR-mediated Lep frameshift-knockout line on the *C57BL/6JGpt* background. Experimental and littermate control mice (*Ins1-Cre^+/-^; SST1.0^f/+^; ob21^+/-^*) were identified by genotyping. *Ins1-Cre^+/-^;GCaMP6f^f/+^* mice (aged 2 - 5 months) were generated by crossing *Ins1-Cre* mice (Jackson Laboratory, Strain#: 026801) and *Rosa26-GCaMP6f^flox^* mice (Jackson Laboratory, Strain#: 028865) lines. *Ins1-Cre^+/-^; GCaMP6f^f/+^; ob21^+/+^* mice were crossed by *Ins1-Cre* mice, *Rosa26-GCaMP6f^flox^* mice and B6-ob mice. And their heterozygous littermates (*Ins1-Cre^+/-^; GCaMP6f^f/+^; ob21^+/-^*) were used as controls.

### Human islets

Human islets were gifted by Shusen Wang (Tianjin First Central Hospital) and were cultured in CMRL1066 (Thermo Fisher Scientific, 11530037) containing 10% FBS (Thermo Fisher Scientific, 10099141C) and 1% Pen/Strep (Gibco, 15140-122).

### Human participants (mixed-meal cohort)

Plasma glucose, insulin, C-peptide, and glucagon concentrations measured during mixed-meal tolerance tests in lean (BMI <25 kg/m²) and overweight (BMI ≥25 kg/m²) individuals were reanalyzed from a previously published dataset^30^; study approval and participant characteristics are as described therein.

### Human pancreatic tissue

Pancreatic sections from lean and obese donors, immunostained for SST, insulin, glucagon, and pancreatic polypeptide (PP), were reanalyzed from a previously published dataset^31^; donor characteristics and ethics approvals are as described in the original study.

### Islet isolation and culture

Mice were euthanized, and freshly prepared collagenase P solution (0.5 mg/mL) was injected into the pancreas via the common bile duct. The perfused pancreas was digested at 37 °C for 15 min, after which they were washed in Hanks’ Balanced Salt Solution containing 0.1% bovine serum albumin (BSA) and pancreatic islets were hand-picked under a stereomicroscope. After isolation (day 0), islets were cultured overnight in RPMI-1640 medium (11879020, Gibco) containing 10% FBS, 8 mM D-glucose, 100 U/mL penicillin, and 100 μg/mL streptomycin at 37 °C and 5% CO₂. Imaging experiments were performed on days 1–2 (10 a.m.–10 p.m.); the interval between isolation and imaging was 17–53 h.

### Adenovirus infection of islets

Islets were infected with recombinant adenoviruses after isolation. Islets were incubated in 200 μL medium for infection for 1 h at 37 °C (approximately 4×10⁶ PFU per islet). Fresh medium was then added to reach a final volume of 2 mL, and the islets were cultured at 37 °C for 16-20 h before imaging.

### Immunofluorescence of islets

Islets were fixed in 4% PFA for 40 min, permeabilized in PBS with 0.3% Triton X-100 for 2 h, and blocked in PBS with 5% BSA and 0.15% Triton X-100 for 1 h at room temperature. Samples were incubated for 2 h at 4 °C with guinea pig anti-insulin (1:200), rabbit anti-somatostatin (1:500), and mouse anti-glucagon (1:500), followed by 1 h at 4 °C with the corresponding Alexa Fluor/DyLight 488-conjugated secondary antibodies (1:1000).

### Microfluidic perifusion system

Microfluidic chips were fabricated from PDMS as described previously^36^. Briefly, positive-relief masters were patterned in SU-8 3050 (Kayaku Advanced Materials) on silicon wafers. Cured PDMS replicas were treated with oxygen plasma (60 W, 20 s, Plasma Cleaner, CIF) and immediately bonding to glass slides, followed by baking at 80 °C for 1 hour to complete irreversible bonding. The islet-trapping region was a stair-like channel of five heights (40, 80, 110, 150, and 300 μm) to accommodate islets of different sizes. Before imaging, chips and solutions were degassed under vacuum for 5 min. Chips were pre-filled with KRBB (125 mM NaCl, 5.9 mM KCl, 2.56 mM CaCl₂, 1.2 mM MgCl₂,25 mM HEPES, 0.1% BSA, pH 7.4) containing 1 mM D-glucose. Pancreatic islets were loaded into the microfluidic chip and imaged on an Olympus SpinSR10 Xplore (40x, NA 0.95) spinning-disk confocal microscope using a 488-nm laser (10% laser intensity, 100 ms exposure time). Islets were kept at 37 °C and 5% CO₂ throughout imaging. Reagents were perfused into the microfluidic chip at a flow rate of 200 μL/h with a TS-1B syringe pump (LongerPump), which was controlled by MATLAB scripts, allowing simultaneous comparison of two perifusion conditions with flexible solution switching.

### Glucose-stimulated hormone secretion assay

Pancreatic islets were isolated from mouse pancreases and divided into three groups: negative control (NC), 1 μM CYN group and 1 μM SST group, with 10 islets per group. Sequential incubation was performed in a 12 well plate pre-loaded with 400 μL stimulation buffer pre-warmed to 37 °C. The stimulation sequence was 1G, 10G, 10G, 10G, 10G, drug-supplemented 10G, drug-supplemented 10G, 10G, 10G, and 10G containing 25 mM KCl. Islets were incubated at 37 °C for 15 min in each stimulation buffer. Upon completion of all incubations, islets were discarded, and supernatants from each step were collected. Secreted insulin and glucagon levels in supernatants were determined by ELISA. Twenty islets from WT and OB mice were collected, respectively. Sequential incubation was carried out in a 12 well plate containing 150 μL stimulation buffer pre-warmed to 37 °C. The stimulation sequence consisted of 1G, 20G, and 20G supplemented with 25 mM KCl. Islets were incubated at 37 °C for 30 min in each buffer. After all incubations were completed, the islets were discarded, and supernatants from each incubation stage were harvested. SST levels in the supernatants were measured by ELISA.

### Quantification of somatostatin concentration by fluorescence equilibrium analysis

Somatostatin (SST) concentration was quantified using a fluorescence-based equilibrium model describing the reversible interaction between SST and the probe. The binding process was represented as:

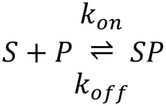

where *S* denotes SST, *P* denotes the unbound probe, and *SP* denotes the SST–probe complex. At any time point *t*, the concentrations of SST, free probe, and bound probe are denoted by [*S*]*_t_*, [*P*]*_t_*, and [*SP*]*_t_*, respectively. The fluorescence intensities of the unbound and bound probe states are defined as *I*_0_ and *I*_1_, respectively.

Assuming that the binding system reached dynamic equilibrium during measurement, the association and dissociation rates satisfy:

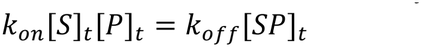

The apparent equilibrium constant was defined as:

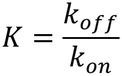

such that:

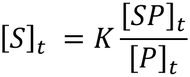

Because the total amount of probe remains constant throughout the measurement, the probe mass balance is given by:

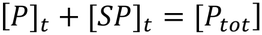

where [*P_tot_*] is the total probe concentration.

To relate binding occupancy to fluorescence output, the minimum fluorescence signal (*F_min_*) was defined as the signal obtained when all probes were in the unbound state:

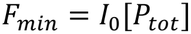

The maximum fluorescence signal (*F_max_*) was defined as the signal obtained when all probes were in the bound state:

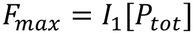

At any time point, the measured fluorescence intensity (*F_t_*) was modeled as the sum of the fluorescence contributions from free and bound probes:

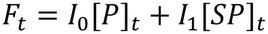

Substituting [*P*]*_t_* = [*P_tot_*] − [*SP*]*_t_* into the above equation gives:

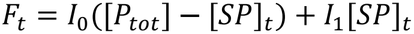

which can be rearranged as:

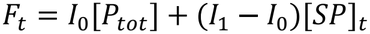

Using the definitions of *F_min_* and *F_max_*, this expression can be rewritten as:

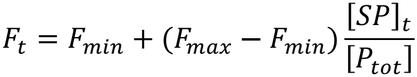

Thus, the fraction of bound probe is:

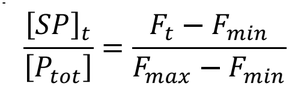

and the fraction of unbound probe is:

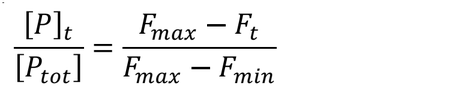

Accordingly,

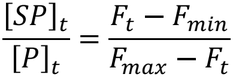

Substitution of this ratio into the equilibrium expression yields the SST concentration:

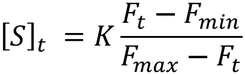

SST concentration was therefore calculated from the measured fluorescence intensity at each time point using the above equation. In practice, *F_min_* was determined experimentally under probe-only conditions in the absence of SST, whereas *F_max_* was determined under saturating SST conditions. *K* was treated as the apparent equilibrium constant for the SST–probe interaction and was obtained by independent calibration or fitting using standards of known SST concentration.

This analysis assumes a single reversible binding equilibrium, constant total probe concentration, and negligible background drift after fluorescence correction. To avoid numerical instability, fluorescence values approaching *F_max_* were interpreted with caution because the denominator (*F_max_*−*F_t_*) becomes small in this regime.

A segment of frames was selected from videos recorded under each experimental condition, and maximum-intensity projection was performed in ImageJ to generate projection images. Cell segmentation was carried out on these projection images using Cellpose to define the region of interest (ROI) for each individual cell. The peripheral fluorescence signal of each cell was measured in ImageJ to obtain the corresponding fluorescence intensity. Data for which the same cellular ROI could not be tracked due to islet displacement were designated as N/A. The SST concentration for each cell was then calculated using the equation described above.

### δ-cell reduction index (δ RI)

The δ RI quantifies the magnitude of hypersecretion of the two principal hormones restrained by δ cells, glucagon and insulin. Because circulating SST does not reliably report δ-cell function, we derived the index from fasting hormone concentrations, exploiting the observation that fasting glucagon and C-peptide are tightly correlated, indicating correlated hypersecretion of both hormones. For each participant, fasting glucagon and C-peptide (as a surrogate of insulin secretion) were first normalized to reference values defined from the lean subgroup. These references were the median fasting concentrations in individuals with BMI < 20 (n = 13), rounded to the nearest order of magnitude: 10 pM for glucagon (actual median 12.17 pM) and 400 pM for C-peptide (actual median 431.24 pM). The δ RI was calculated as the mean of the two resulting fold-changes, providing a single value that integrates the degree of glucagon and insulin hypersecretion and, by extension, the magnitude of δ-cell restraint loss.

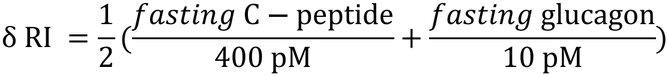

### Image Analysis and Quantification of Sensor responses

Fluorescence intensity was extracted from manually defined regions of interest (ROIs) placed on islet cell using Fiji. For each ROI, background fluorescence was subtracted using the mean intensity of a cell-free region. *ΔF/F₀* was calculated as (*F* − *F*₀)/*F*₀ × 100%, where *F*₀ is the median fluorescence during the 60-s window immediately preceding each stimulus. Oscillation parameters were extracted from the *ΔF/F ₀* traces. **Period**. The oscillation period was defined as the time interval between two successive oscillation peaks. **Peak amplitude**. Peak amplitude was defined as the maximal Δ*F*/*F*₀ reached within the response window relative to the corresponding baseline. **Time-to-peak (*T*_up_)**. Time-to-peak was defined as the time duration from the onset of an individual oscillation transient to its peak. **Signal-decay time constant.** The decay phase, defined from *t*_peak_ until the trace returned to within 10% of the pre-stimulus baseline, was fitted for each trace with a single-exponential decay function, so the half-life of the signal as t_1/2_=τ⋅ln2.

### Statistics

Statistical analyses were performed using GraphPad Prism 10. Exact p values are reported in the Source Data; asterisks denote *p < 0.05, **p < 0.01, ***p < 0.001 and ****p < 0.0001; ns, not significant (p ≥ 0.05). Box plots show the mean with min–max range; individual data points are overlaid. For each panel, n denotes the number of secretory events, cells, islets and mice as indicated in the figure legends.

## Data availability

Mouse lines generated in this study are available from the lead contact under a materials transfer agreement. The SST1.0 sensor has been deposited at Addgene (Plasmid #208664) and is also available through Westlake University’s WeKwikGene platform (Cat. No. 0000387). Source data underlying all figures are publicly available in Mendeley Data. All other data supporting the findings are available from the corresponding author upon reasonable request. Source data are provided with this paper.

## Code availability

All custom analysis code has been deposited on GitHub and is publicly available from the date of publication.

## Acknowledgements

We are grateful to Beichen Xie, Qiaochu Wang, Wuguang Lu, Micheal Zhu and Tao Yang for helpful discussions. This work was supported by Chinese Institutes for Medical Research-Beijing to H.R., Beijing Nova Program (Grant No. 202604841195) to H.R. This work was supported by grants from the National Natural Science Foundation of China (82570940 to R.L. and H.R., 82470842 to S.W., 32525003 and 31925017 to Y.L., 32601528 to H.W). Tianjin Municipal Health Commission (TJWJ2024MS016 to R.L.). National Key Research and Development Program of China (2024YFA1109002 to S.W.). Noncommunicable Chronic Diseases-National Science and Technology Major Project (2023ZD0507000 to Q.F.). The New Cornerstone Science Foundation through the New Cornerstone Investigator Program (to Y.L).

## Author contributions

H.R. and X.J. conceived and supervised the study and wrote the manuscript. X.J., D.L., C.Z., Y.D. and S.Y. designed and performed the experiments. R.L. T.L., L.Z. and S.W. contributed to human islet experiments supervision. W.Q., H.W., T.Z., L.G., Z.H. and Y.L. contributed to SST1.0 sensor experiments supervision. Q.F. is coinventor on human MMTT test sample used in this study.

## Additional Information

Supplementary information: **Supplementary Table 1**; **Video 1.** Glucose-stimulated SST release in control *Ins1-Cre^+/-^;SST1.0^f/+^* islet under sequential stimulation: 1 mM glucose (1G), 20 mM glucose (20G), 1 mM glucose washout (1G), diazoxide (dia), and exogenous somatostatin (300, 500, 1000 nM). **Video 2.** Glucose-stimulated SST release in high-fat-diet *Ins1-Cre^+/-^;SST1.0^f/+^* islet under sequential stimulation: 1G, 20G, 1G, dia, and exogenous somatostatin (300, 500, 1000 nM). **Video 3.** Glucose-stimulated SST release in *Ins1-Cre^+/-^;SST1.0^f/+^;ob21^+^*^/-^ (WT) and *Ins1-Cre^+/-^;SST1.0^f/+^;ob21^+^*^/+^ (OB) islet under sequential stimulation: 1G, 20G, 1G, dia, and exogenous somatostatin (300, 500, 1000 nM).

